# Tall grasslands with seed-bearing stems, woody vegetation, and dense nesting grass cover are key habitat requirements for the Endangered Marsh Seedeater *Sporophila palustris*

**DOI:** 10.64898/2026.12.16.774165

**Authors:** Joaquín Aldabe, Javier Vitancurt, Pablo Rocca

## Abstract

The Marsh Seedeater is an endemic and Endangered bird species that depends strictly on wet tall grasslands, yet necessary ecological information to guide its management and habitat restoration remains scarce. In this study, we evaluated which habitat variables influence species occupancy in one of its breeding areas using a spatial multi-season occupancy model. In addition, we conducted nest searches to assess whether grassland height and density within nesting microhabitat differ from the immediate surroundings. The study was conducted along national road verges in eastern Uruguay. We found that the Marsh Seedeater selected patches with high availability of seeds on tall grass stems—its main food resource—and with the presence of woody vegetation used as perches. The species used grasslands with a median height of 70 cm (IQR: 50–110 cm). We located 11 nests, all situated in patches with greater vegetation height and density than the surrounding habitat (≈10 cm difference on average), possibly as a concealment strategy against predators. In addition, nests were located closer to the road than to the inner fence delimiting the verge from adjacent private fields. This is in line with the possibility that roads are acting as partial barriers to predators. In contrast to previous reports describing clutches of two eggs only, almost half of the found nests contained three eggs or three nestlings. In this work we found that the Marsh Seedeater can use edge grassland patches, even within landscapes highly transformed by agriculture, suggesting an opportunity for conservation and restoration actions in these marginal areas. However, more research is needed in order to assess whether road associated disturbances (such as vehicle traffic) are impacting breeding success and adult survival.

## Introduction

The Marsh Seedeater *Sporophila palustris* is a poorly known grassland bird endemic to southern South America associated with wetlands. The species is currently classified as Endangered, with an estimated global population of only 2,000–3,000 individuals (BirdLife International 2025). It is a migratory species, breeding in the grasslands of the Río de la Plata region in north-east Argentina, Uruguay, and southern Brazil. Its non-breeding grounds are located in eastern Paraguay and Mato Grosso do Sul, Brazil (Dias et al. 2023; Silva 1999). Both breeding and non-breeding areas face critical agriculture land use transformation negatively impacting the species habitat.

The Marsh Seedeater is also negatively affected by traditional livestock management. As it is a tall-grass specialist (Azpiroz et al. 2012), cattle grazing pressure usually reduces grass height below suitable levels (Vizentin-Bugoni et al. 2013). Other threats include capture for the cage-bird trade. The critical conservation status of this species calls for urgent habitat management and restoration, but ecological knowledge to guide those actions remains limited.

Similar to other Sporophila Seedeaters, grass seeds (Poacea Family) retained on standing stalks appear to be a critical resource for the Marsh Seedeater (Silva 1999; Vizentin-Bugoni et al. 2013, Franz et al. 2024). Unlike many other grass-seed–feeding birds, most Sporophila Seedeater rarely exploits seeds available on the ground, suggesting a strong dependence on specific vegetation structure and phenological stages. Consistent with this specialization, the timing of the Marsh Seedeater migratory movements appears to track spatial and temporal variation in local seed availability (Dias et al. 2023). Despite this, no study has directly evaluated the relationship between seed availability and the occurrence of the species.

Perches are an important resource for many grassland birds in the Pampas region (Aldabe et al. 2023a). The Marsh Seedeater has been observed perching during nest construction, presumably to maintain vigilance (Vizentin-Bugoni et al. 2013), suggesting that shrubs or other tall woody vegetation may be important. Whether perch availability is actively selected during habitat patch selection remains unclear, but if so, this attribute would be highly relevant for informing habitat management and restoration efforts.

The Marsh Seedeater nests in grasses or small shrubs, typically at approximately 40 cm above ground level (Vizentin-Bugoni et al. 2013). Many ground nesting grassland birds selectively use microhabitats with greater vegetation height and density to increase nest concealment and reduce predation risk (Fondell and Ball 2004). However, it remains unknown whether, within the patches used for nesting, the Marsh Seedeater locates their nest in taller and denser vegetation. This information is key to providing nesting habitats to the species.

Based on the above-mentioned knowledge gaps, here we evaluated whether the amount of grass seeds retained on standing stems and quantity of woody vegetation as perching sites influence habitat occupancy by the Marsh Seedeater. We also conducted nest searches to assess whether nests are located in patches with greater vegetation height and density than the surrounding habitat. Last, we report data on clutch size and nest height to complement existing information. This study provides the first quantitative assessment of habitat selection in the species and offers information relevant for habitat management and restoration within its breeding range.

## Methods

We conducted the study in the western basin of Laguna Merín, southeastern Uruguay (Figure 1), a region characterized by flat terrain with poorly drained soils and internationally important wetlands included in the *Bañados del Este y Franja Costera* Ramsar site. Agriculture dominates the landscape, mainly rice and soybean cultivation and livestock grazing, which has led to a marked reduction in wetland area. However, remnant wetlands and wet grasslands persist, including tall wet grassland strips along national road verges (Figure 2). These verges are 20–25 m wide on each side of the road, are under state jurisdiction, and are separated from adjacent private lands by a fence. In these road verges, we identified a population of the Marsh Seedeater (Aldabe et al. 2009).

**Figure 1.**
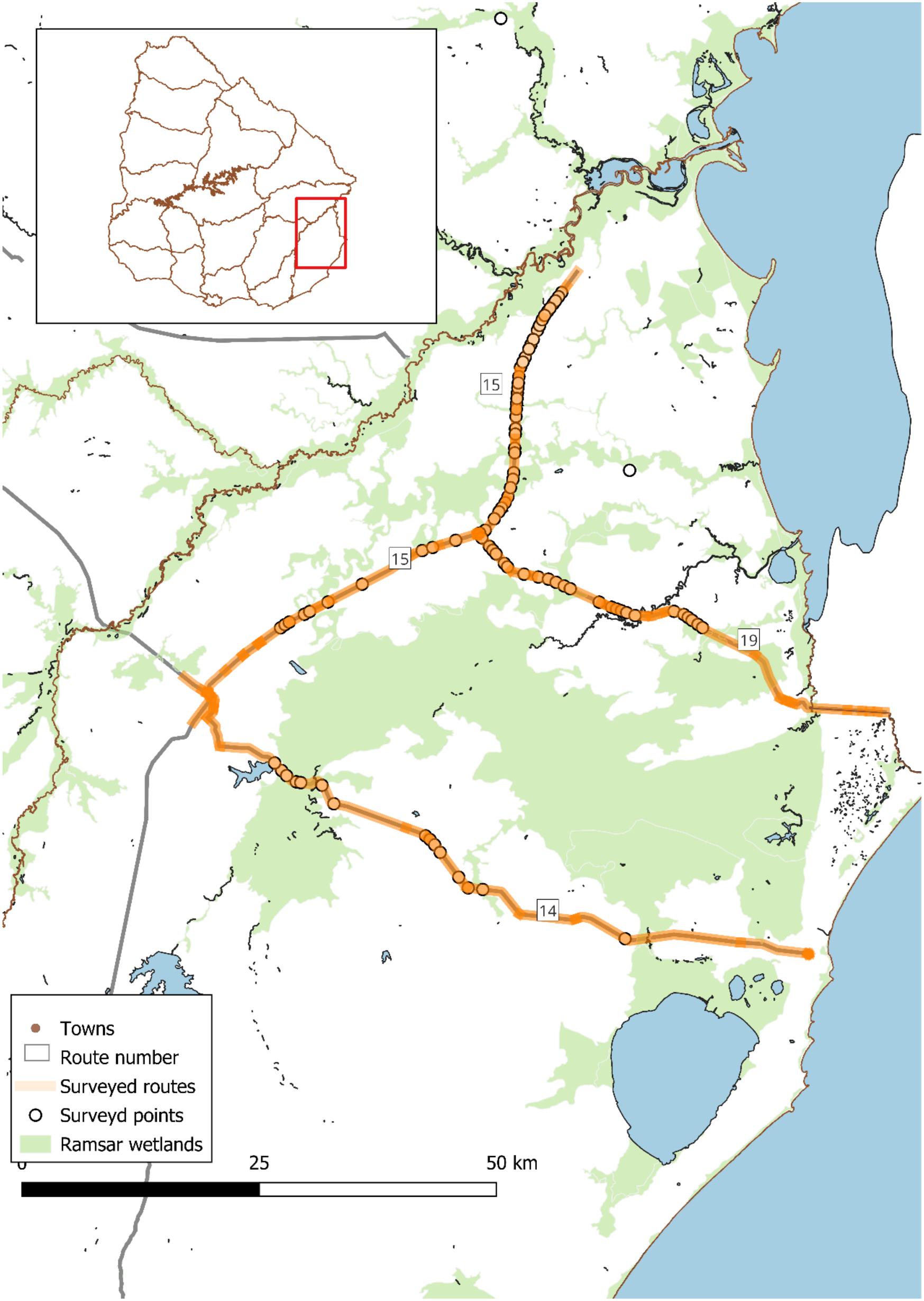
Study area highlighting the routes where survey points were located. Ramsar wetlands area indicated. Other small scale wetlands patches are present but not shown here.

**Figure 2.**
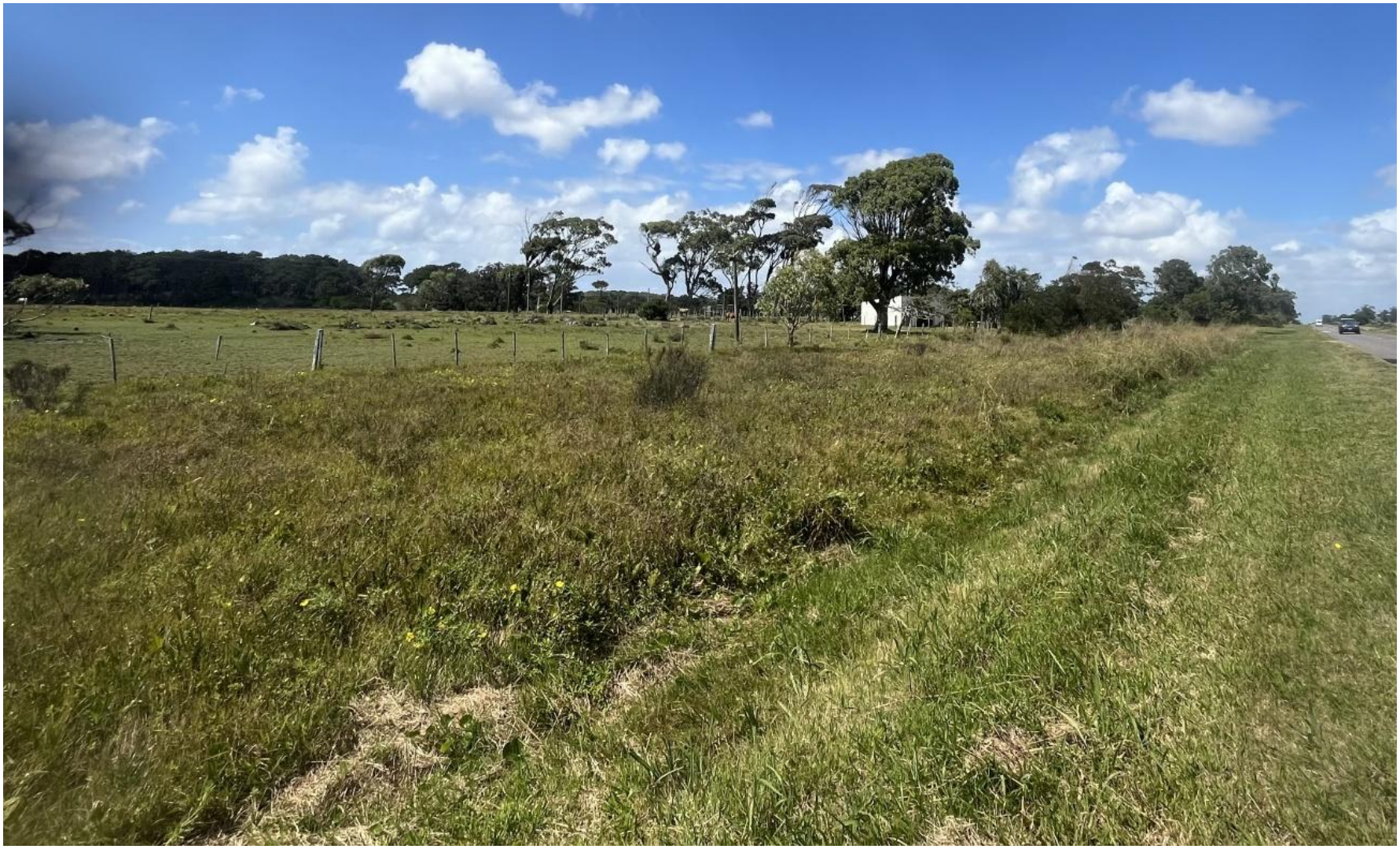
Tall grassland strips along national road verges, bounded by the road and adjacent fences separating them from private land; strip width is typically 20–25 m on each side of the road.

### Sites selection and bird surveys

Along 167 km of National Routes 14, 15, and 19, we selected 90 survey sites located in wet grasslands taller than 30 cm, as the species is known to use exclusively tall grasslands in lowlands (Azpiroz et al. 2012). Sites were selected using a systematic random design at 500 m intervals. We defined a site as a 100 m roadside grassland segment, based on previous observations of individual movements within breeding areas (Vizentin-Bugoni et al. 2013). When a selected segment lacked tall grassland, it was excluded and sampling continued until a patch with an average vegetation height exceeding 30 cm was found.

During the first year of the study in 2013 we selected the sites, conducted exhaustive searches for seedeaters at each site, and measured environmental variables. In subsequent seasons in 2016 and 2018, bird surveys and environmental measurements were conducted at exactly the same sites.

We visited each site at least once during three breeding seasons (2013, 2016, and 2018), between December and February (austral summer). We carried out temporal replicates at intervals of 2–10 days to estimate detection probability and to fit statistical models accounting for imperfect detection (see Statistical modeling below). We conducted surveys between 06:00 and 11:00 h and between 15:00 and 19:00 h.

### Nest surveys

In December 2015, we conducted exhaustive nest searches by observing female behavior, as females are responsible for incubation (Vizentin-Bugoni et al. 2013). Once a female was detected, we carefully observed her until she entered a grass tussock where the nest was presumably located. When a nest was found, we measured grass height at the nest site and in the immediate surrounding area using the Robel pole method (see below). We first took four visual obstruction readings (VOR) at the exact location of the nest, one from each cardinal direction. We then took VOR at four points (within the road verge) systematically and randomly located every 20 m while walking in a straight line along the center of the roadside verge (i.e. equidistant from the road and the fence delimiting the verge). At each random point, we took two visual obstruction readings and averaged them. The four readings obtained at each random point were averaged to obtain a single VOR value. The four VOR measurements at the nest were also averaged to be compared with that of the surrounding random points. When measuring habitat features around nests, we followed the nest-monitoring protocol of Martin and Geupel (1993). After visiting a nest, we continued walking past it rather than retracing our steps, with the aim of extending our scent trail beyond the nest and reducing the likelihood that predators following the trail would locate it. To count eggs, we used a small stick or pen rather than touching them directly with our fingers. We minimized the time spent at each nest and used a wooden stick to manipulate vegetation during habitat measurements, avoiding direct contact with our hands. Whenever possible, we inspected nest contents using binoculars to minimize disturbance.

### Measurement of habitat variables

At each of the 90 sites and in each year, we quantified grassland vegetation height and density, the number of seed heads on grass stems, and the abundance of woody plants (i.e. plants with hard, persistent stems made of wood, such as trees and shrubs). We conducted measures along 100 m of roadside verge. We measured habitat variables on the side of the road where birds were detected. When we did not detect birds, we took measurements on the side with the largest apparent area of tall grassland; when both sides were similar, we selected the sampling site at random. At each site, we measured variables once per season.

We used the visual obstruction reading method (VOR) with a Robel pole (Robel et al. 1970) to estimate grassland height. This method consists of quantifying the visual obstruction caused by vegetation on a 1.8 m pole divided into 10 cm segments, viewed from a horizontal distance of 4 m at an eye height of 1 m above ground level. In this way, the VOR provides an estimate of the height at which grassland vegetation reaches a high vertical density. This technique has been widely used in studies of grassland bird habitat selection (Fisher and Davis 2010). At each site, we took five VOR measurements, systematically and randomly located every 20 m while walking in a straight line along the center of the roadside verge (i.e. equidistant from the road and the fence delimiting the verge).

To quantify the availability of seed heads on grass stems, we used 1 m × 1 m quadrats placed in a systematic-random design every 20 m. In total, along the 100 m roadside verge at each site, we sampled six quadrats. Within each quadrat, we counted the number of seed heads present on stems taller than 1 m. To relate seed availability to the occurrence of the Marsh Seedeater (see below), we summed the total number of seed heads recorded across the six quadrats. In addition, we counted the number of woody plants (i.e. trees and shrubs) along the 100 m of roadside verge.

### Statistical modeling

We modeled the occupancy probability of the Marsh Seedeater using a hierarchical spatio-temporal model implemented in the *spOccupancy* package (function *stPGOcc*; Doser et al. 2022). This approach allows the simultaneous incorporation of environmental covariate effects, imperfect detection, and spatial and temporal dependence among sites and years.

At the ecological (state) level, the latent occupancy state for site *i* in year *t* was modeled as

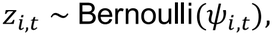

where occupancy probability *ψ_i_*_,*t*_ was defined on the logit scale as a function of site-level covariates and spatio-temporal random effects:

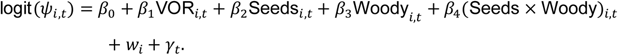

“VOR” represents grassland height and density (i.e. visual obstruction reading), “Seeds” the availability of herbaceous seed heads at 1 m height, and “Woody” the abundance of trees and shrubs. All continuous covariates were standardized (mean = 0, SD = 1) prior to analysis. The spatial random effect *w_i_*was modeled using a Nearest-Neighbor Gaussian Process (NNGP) to capture spatial autocorrelation among sites, while the temporal random effect *γ_t_*followed a first-order autoregressive structure (AR(1)) to account for temporal persistence among years and gradual interannual variation not explained by the measured covariates (see random effects specification in Supplementary material Appendix S1).

At the observation level, detections for site *i*, year *t*, and survey *j* were modeled as

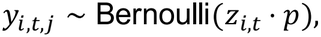

where *y_i_*_,*t*,*j*_denotes detection/non-detection data and *p* is the detection probability. Detection probability was assumed to be constant across sites and years due to the homogeneity of sampling effort (i.e. surveys conducted during periods of peak avian activity) and similar habitat structure among sites (e.g. comparable grass height).

The model was fitted using Markov chain Monte Carlo (MCMC) with three independent chains. Convergence was assessed using potential scale reduction factors (R̂) close to 1 and adequate effective sample sizes. Model fit was evaluated via posterior predictive checks by comparing summary statistics derived from simulated and observed data. This hierarchical spatio-temporal framework provides robust estimates of occupancy probability, separates environmental effects from spatial and temporal structure, and enables spatially explicit predictions with associated measures of uncertainty.

To evaluate whether visual obstruction differed between the nest and its immediate surroundings, we fitted a linear mixed-effects model with a Gaussian error distribution using restricted maximum likelihood (REML). Visual obstruction, measured in centimeters, was used as the response variable, and a two-level factor (“nest VOR” and “surrounding VOR”) was included as the explanatory variable. Because each nest contributed paired measurements (nest and surrounding), we included a random intercept for nest identity to account for the non-independence of observations and to capture structural variation among nests. Significance tests for fixed effects were obtained using the Satterthwaite method to approximate degrees of freedom (Luke 2017). In addition, we applied a paired *t*-test to evaluate whether nest distance to the road differed significantly from nest distance to the fence that delimitates the verge with the private field.

## Results

The mean percentage of observed occupied sites (i.e. naive occupancy) across years was 19.5% (range: 13–27%), as these estimates do not account for imperfect detection. Model fit assessment using *posterior predictive checks* based on the Freeman–Tukey statistic indicated adequate model performance. The global Bayesian *p*-value was 0.52, suggesting good agreement between observed data and data simulated by the model. Year-specific values also supported a satisfactory fit (0.83, 0.36, and 0.37 for years 1, 2, and 3, respectively), with no evidence of systematic over or underfitting (Supplementary material Figure S1).

Occupancy probability was strongly associated with vegetation structure. Both seed-head availability (Seeds) and the number of woody plants had positive effects on occupancy (Figure 3); however, these effects were conditional, as indicated by a positive and significant interaction between the two covariates (β on the logit scale = 1.60, 95% CI: 0.3‒3.16; Table 1). Holding woody plants at their mean value, a one–standard deviation increase in seed-heads augmented the estimated occupancy probability from 0.21 to 0.39 (β on the logit scale = 0.85, 95% CI: 0.33–1.47). Conversely, holding seed-heads at its mean, an equivalent increase in the number of woody plants raised occupancy from 0.21 to 0.49 (β on the logit scale = 1.29, 95% CI: 0.26–2.41).

**Figure 3.**
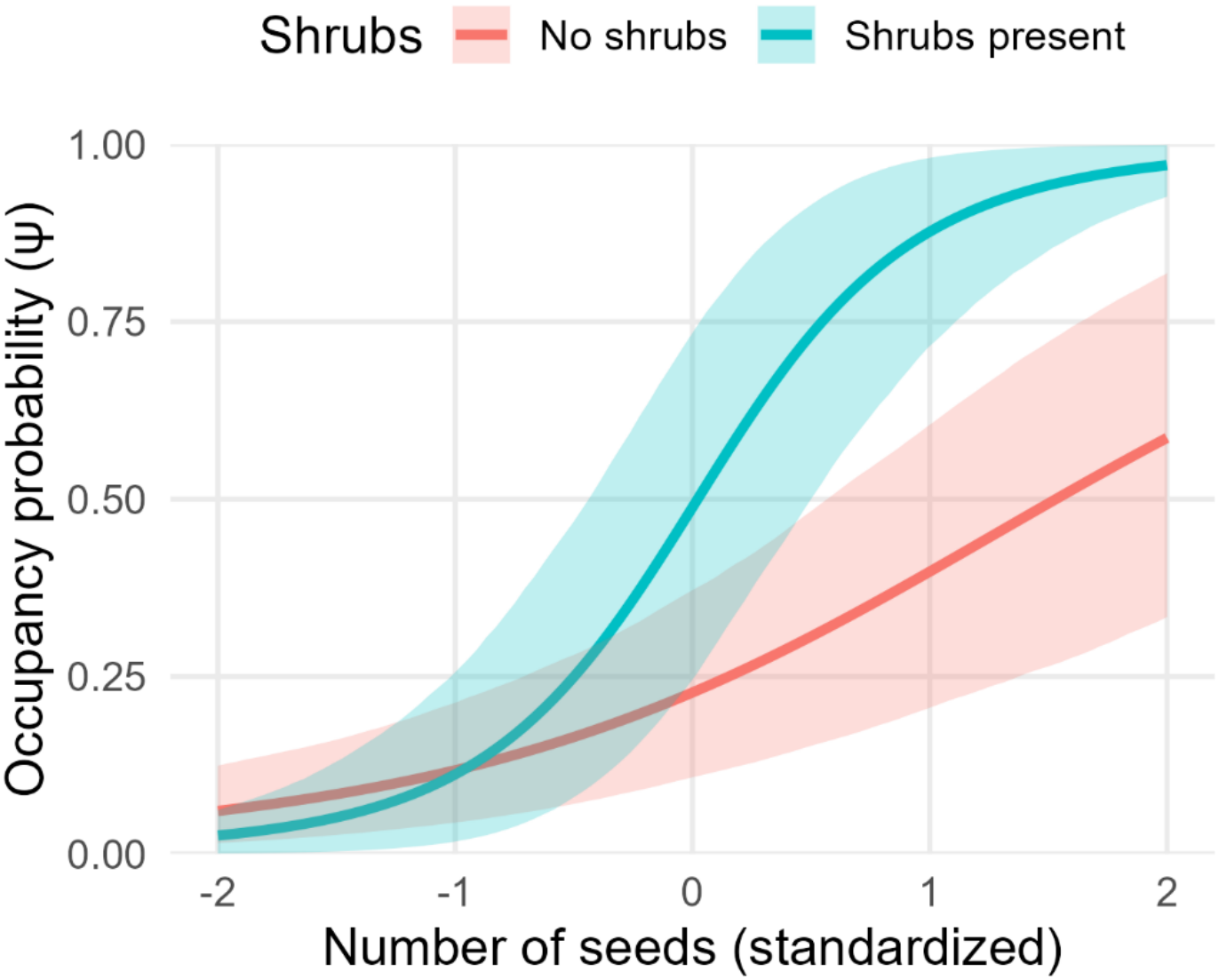
Predicted probability of occupancy (ψ) as a function of tall seed head availability (standardized), contrasting sites with shrub presence and absence. Occupancy increased with seed availability in both cases, but the effect was markedly stronger when shrubs were present. Sites with shrubs showed a steep increase in occupancy, reaching high probabilities at intermediate to high seed availability, whereas sites without shrubs exhibited a weaker, more gradual response and consistently lower occupancy across the gradient. Shaded bands represent 95% credible intervals.

**Table 1.** Spatio-temporal occupancy model. Posterior means, standard deviations (SD), 95% credible intervals (CI), Gelman–Rubin convergence statistic (R̂), and effective sample size (ESS) are shown.

| Occupancy (logit scale) |  |  |  |  |  |  |  |
| Parameter | Mean | SD | 2.5% | 50% | 97.5% | R̂ | ESS |
|---|---|---|---|---|---|---|---|
| Intercept | -1.3119 | 0.6396 | -2.5406 | -1.3296 | 0.0591 | 1.0008 | 3,612 |
| VOR | -0.0268 | 0.2852 | -0.6053 | -0.0223 | 0.5232 | 1.0006 | 20,067 |
| Seeds | 0.8536 | 0.2907 | 0.3297 | 0.8372 | 1.4717 | 1.0004 | 13,059 |
| Woody | 1.2852 | 0.5489 | 0.2646 | 1.266 | 2.4149 | 1.0004 | 16,496 |
| Seeds × Woody | 1.6042 | 0.7322 | 0.2957 | 1.5601 | 3.1626 | 1.0002 | 13,097 |
| Detection (logit scale) |  |  |  |  |  |  |  |
| Parameter | Mean | SD | 2.5% | 50% | 97.5% | R̂ | ESS |
| Intercept | 0.1551 | 0.2395 | -0.3139 | 0.1563 | 0.622 | 1.0004 | 31,330 |
| Spatio-temporal covariance parameters |  |  |  |  |  |  |  |
| Parameter | Mean | SD | 2.5% | 50% | 97.5% | R̂ | ESS |
| sigma.sq | 1.9763 | 1.6496 | 0.3052 | 1.5282 | 6.2347 | 1.0029 | 2,319 |
| phi | 0.0124 | 0.0081 | 0.0005 | 0.0121 | 0.0261 | 1.0069 | 5,627 |
| sigma.sq.t | 0.9092 | 1.0855 | 0.1497 | 0.6039 | 3.521 | 1.0027 | 12,426 |
| rho | 0.0754 | 0.39 | -0.6798 | 0.09 | 0.7668 | 1.0003 | 22,243 |

These effects were markedly amplified when both covariates were high: in sites with simultaneously high seed heads and woody plant abundance, occupancy probability reached approximately 0.92, providing evidence of a synergistic effect between seed-heads and woody vegetation. In contrast, we found no clear evidence of an effect of VOR on occupancy (β on the logit scale = −0.03, 95% CI: −0.61–0.52). Detection probability, modeled as constant, was moderate (mean = 0.54 on the probability scale; intercept on the logit scale = 0.16, 95% CI: −0.31–0.62).

The spatial component of the model revealed substantial residual environmental variability among sites (σ² = 1.98, 95% CI: 0.31–6.23). The spatial decay parameter (φ = 0.012, 95% CI: 0.0005–0.026) indicated short-range spatial dependence, such that nearby sites exhibited similar occupancy probabilities even after accounting for the environmental covariates included in the model. Spatial correlation declined to values below 0.10 at approximately 186 m and became negligible (correlation < 0.01) beyond 370 m, indicating marked but short-range spatial autocorrelation. The model predicted a higher concentration of sites with high occupancy probabilities in the northern portion of the study area, particularly around the town of Cebollatí, consistently across the three breeding seasons (Figure 4).

**Figure 4.**
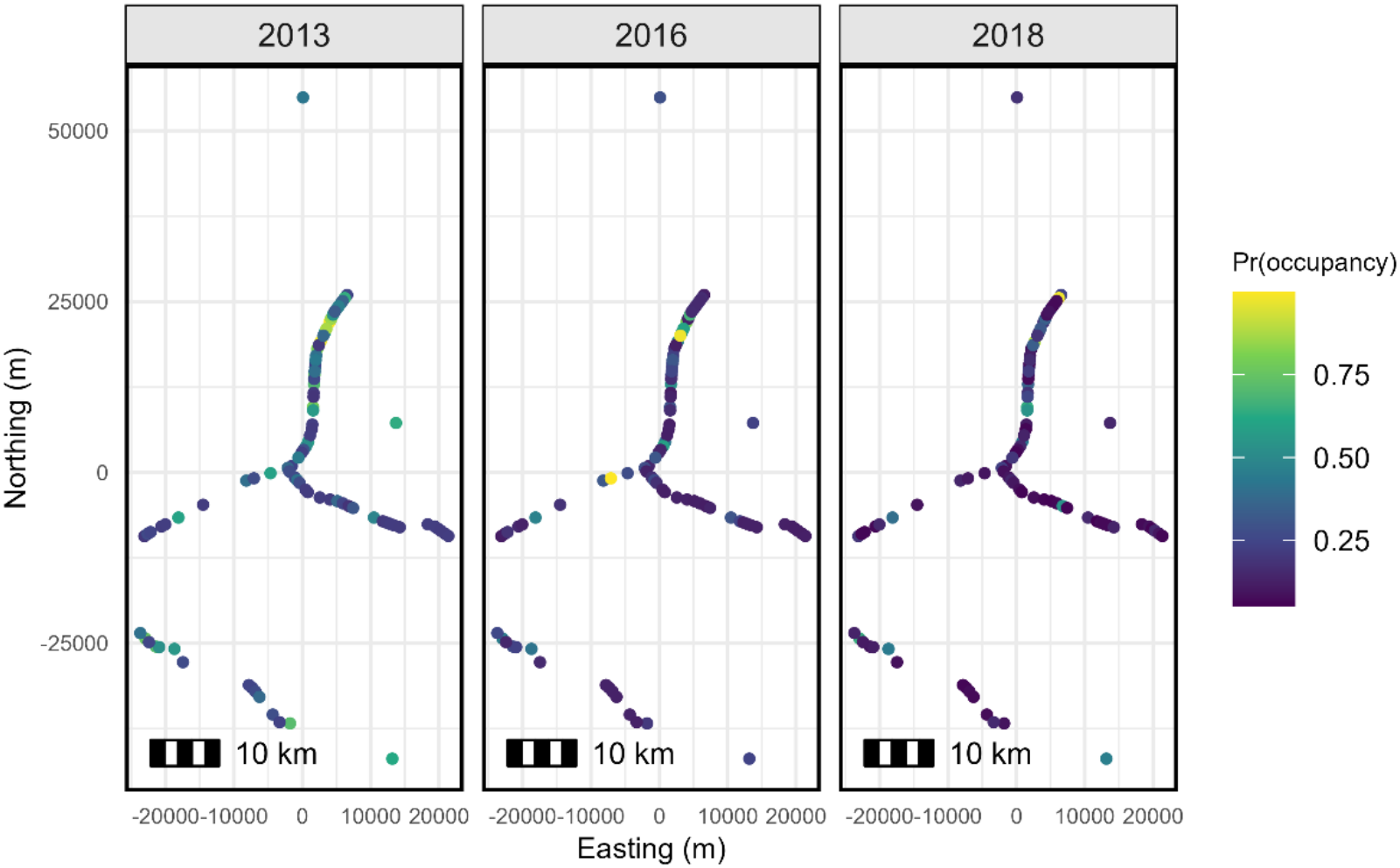
Spatial predictions of occupancy probability for the 2013, 2016, and 2018 breeding seasons. Predicted occupancy exhibited broadly similar spatial patterns among years, with relatively higher probabilities concentrated along the north sector of the road network. Interannual variation in occupancy was evident. Colors indicate predicted probability of occupancy (Pr(occupancy)); coordinates are shown in meters (UTM), and the scale bar represents 10 km.

Residual temporal variation was moderate (σ²_t_ = 0.91, 95% CI: 0.15–3.52), and the AR(1) temporal autocorrelation parameter indicated low persistence across years (ρ = 0.08, 95% CI: −0.68–0.77), suggesting that interannual differences in occupancy do not follow a strongly structured temporal pattern (Table 1).

Birds used grasslands with a mean vegetation height of 87 cm (range: 15–280 cm). The median height was 70 cm, and the central 50% of records fell between 50 and 110 cm, indicating that the most frequently used grassland heights were concentrated within this interval (Supplementary material Figure S2).

We found 11 distinct nests. Five nests contained three eggs or three nestlings (three nests with three eggs and two with three nestlings). Nests were located in grassland patches with greater vegetation height and higher vegetation density (VOR) than random points in the immediate surroundings of the nest (Figure 5; Supplementary material Figure S3; Supplementary material Table S1). Mean visual obstruction in the surrounding environment was 61.9 cm, whereas at nest sites it was approximately 10 cm higher. Variation among nests was substantial (± 9.07 cm SD; Supplementary material Figure S3).

**Figure 5.**
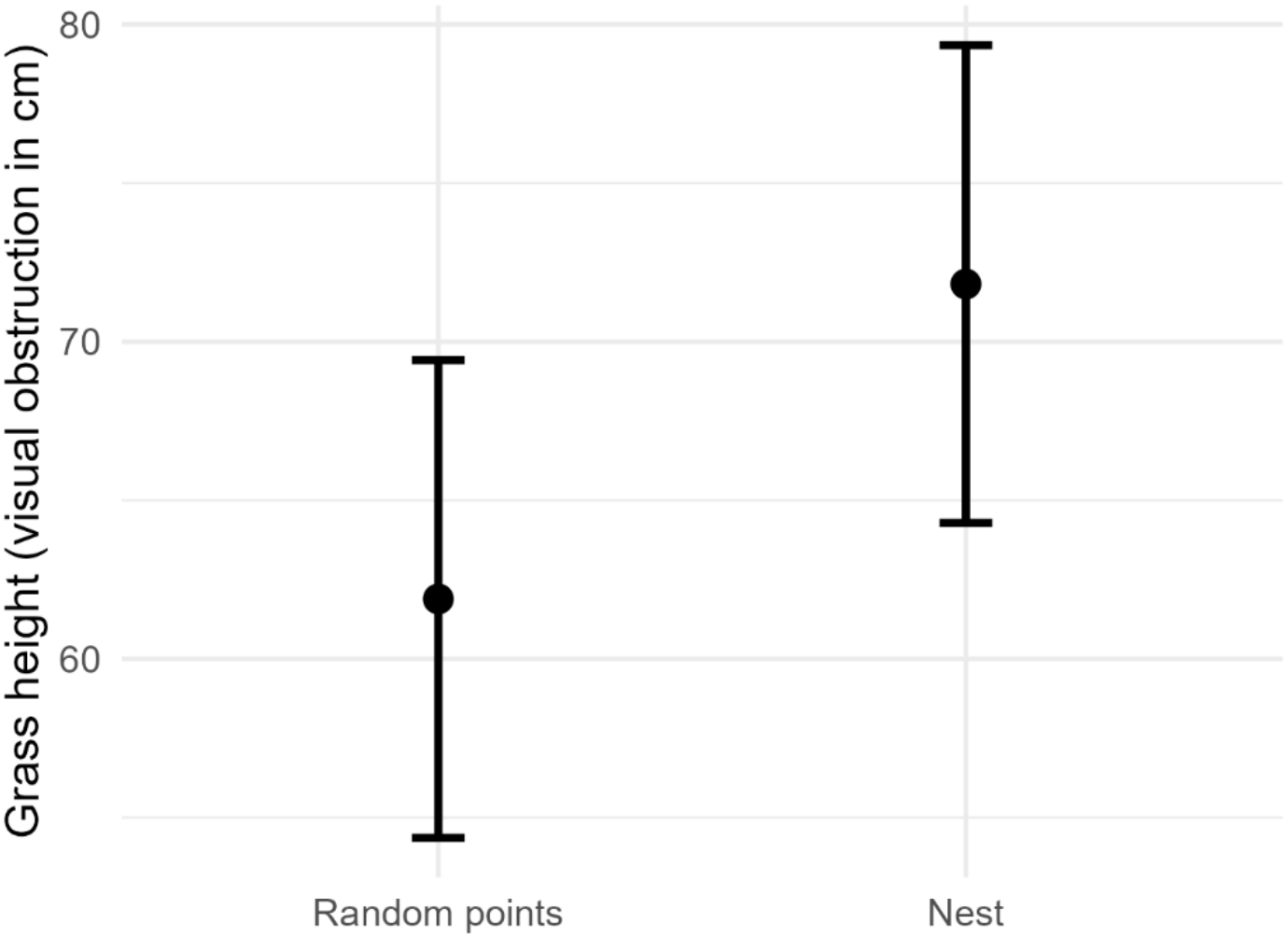
Mean grass height (visual obstruction, cm) measured at nest sites and at randomly selected points within the surrounding grassland. Grass height was higher at nest sites than at random points, indicating that nests were placed in patches with taller and denser vegetation. Points show means and error bars represent uncertainty around the estimates (± SE).

Nests were located significantly closer to the road (mean = 5.0 m, IQR = 2.5 m) than to the fence delimiting the verge (mean = 22.7 m, IQR = 6.05 m; *t* = −5.5, *df* = 10, *P* < 0.01; Figure 6). The mean height at which nests were placed was 29 cm above ground level (IQR: 20.7–36.0 cm; range: 12–46 cm).

**Figure 6.**
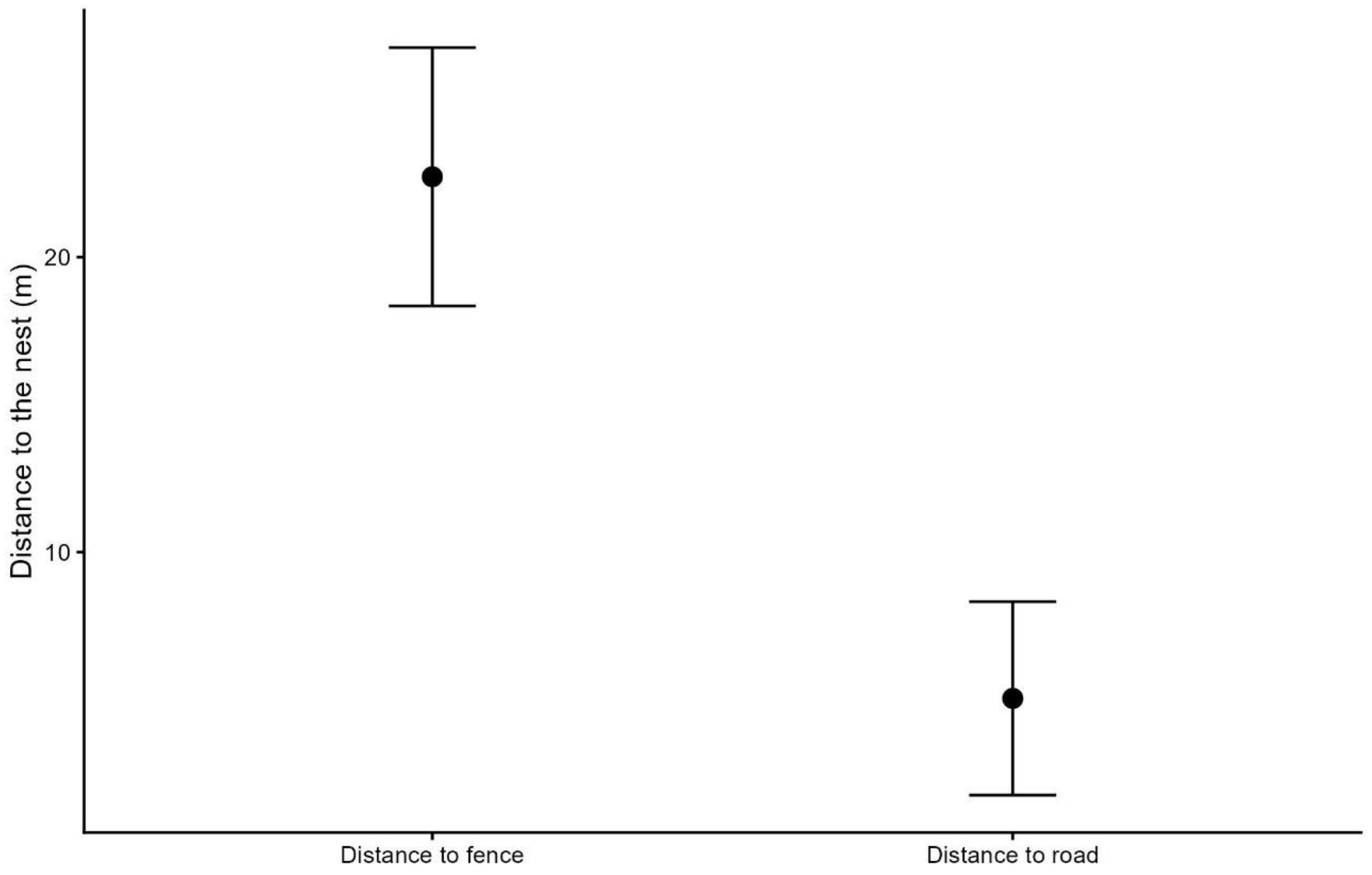
Mean distance of nests to the road and to the fence delimiting private land. Nests were located substantially closer to the road than to the fence, indicating a non-random placement of nests within road verges. Points represent mean distances, and error bars indicate uncertainty around the estimates (± SE). AI Chat GPT 5.0 was used to improve English translation and readability

## Discussion

The Marsh Seedeater is one of the most threatened grassland bird species in the Río de la Plata region of southern South America, primarily due to habitat modification. However, information on its ecological requirements remains scarce, limiting effective habitat restoration and conservation efforts. In this study, we found that sites that present both a high availability of seeds on tall grass stems (main food resource) and the amount of woody vegetation to perch were selected by the Marsh Seedeaters. In addition, within their breeding territories, nests were located in microhabitat patches with greater grassland vegetation height and density compared to the immediate surroundings, possibly enhancing concealment from predators. This study provides novel and essential information to guide habitat management and restoration for a species that is highly vulnerable at a global scale, while also contributing to broader understanding of how vegetation structure and resource availability shape habitat selection and nesting microhabitats in grassland birds.

Our results confirm that the availability of seeds on grass stems is a fundamental aspect of the biology of this species. Although previous studies informed on the relevance of seeds for the species (Dias et al. 2023; Silva 1999; Vizentin-Bugoni et al. 2013) our study is the first one that directly measured seed abundance and quantified its relationship with feeding habitat selection at the patch scale. This finding is consistent with our field observations, in which both males and females were frequently observed feeding on these seeds, particularly on grass species such as *Paspalum urvilliei*, which is characteristic of flood-prone environments. We also detected Marsh Seedeater feeding on *Eriochloa punctata*. Other grass observed in the habitat were *Setaria parviflora*, *Paspalum exaltatum*, *Paspalum plicatulum* and *Paspalum dilatatum*, *Calamagrostis viridiflavescens var. montevidensis*.

When patches with high seed availability also contained woody vegetation, the probability of occupancy by the Marsh Seedeater increased. This synergistic effect of both variables is consistent with the species’ reliance on abundant food resources, as well as the availability of perches used for vigilance and for attracting females early in the breeding season. This result is consistent with previous works, that reported small-size grassland birds tend to select habitat with woody vegetation to perch (Aldabe et al. 2023a). During fieldwork, males were frequently observed vocalizing from perches approximately 2 m above the ground. Females were less frequently observed using perches, possibly due to their greater involvement in parental care activities. Males exhibited pronounced territorial behavior, vocalizing actively for much of the day from elevated perches and frequently engaging in physical disputes with other males.

Within selected habitat patches, nest placement reflected a finer-scale selection of vegetation structure. Similar to Tawny-bellied Seedeater *Sporophila hypoxantha* (Franz et al. 2025), nests were located in grasslands that were denser and taller than the immediate surroundings within each patch. This is consistent with regional studies that showed ground-nesting grassland birds select microhabitats with greater vegetation cover, likely to reduce predation risk (e.g. Cozzani and Zalba 2009). In this sense, Browne et al. (2021) found that Iberá Seedeater nests were more successful when vegetation concealment at the nest was higher.

In addition, several nests were located closer to the road than to the fence delimiting the road verge. This pattern is unlikely to be explained by higher search efficiency near the road, as nests were located through careful tracking of females. Previous studies in Argentina suggest that grassland bird nests located closer to roads experience lower predation rates, possibly because predators avoid these areas due to the risk of vehicle collisions (Depalma and Mermoz 2019) or because pavement do not offer resources for these predators. Marsh Seedeaters may be selecting nesting sites close to roads, which could function as a partial barrier against predators.

We detected repeated occupancy of the Marsh Seedeater over the 2013–2018 period. This observation is consistent with a sustained Marsh Seedeater use of this habitat over time. Although many studies have reported grasslands in roadside borders as suitable habitat for grassland (e.g. Depalma and Mermoz 2019; Shochat et al. 2005), we cannot discard a low Marsh Seedeaters survival rate owed to disturbance or traffic collisions. Banding and monitoring survival over time is necessary to confirm the value of road verges for this species. Similarly, nest success needs to be assessed in order to confirm this habitat as valuable for Marsh Seedeater breeding.

Along these same verges, we recorded other threatened and endemic species using this habitat, including *Xanthopsar flavus* (EN) and *Limnoctites rectirostris* (NT). Our general results add to previous studies from the region and other continents showing that road verges and marginal grasslands can support valuable avifauna and other components of biodiversity (Arenas et al. 2017; Depalma and Mermoz 2019), and contribute to the design of multifunctional landscapes. Accordingly, road verges can act both as potential suitable breeding and feeding habitat for Marsh Seedeater and as biological corridors for other biodiversity (Garibaldi et al. 2023).

At a regional scale, the extent of occurrence of the species has been estimated at 122,408 km² (Dias et al. 2023). However, considering the importance of seed availability and the presence of woody vegetation used as perches we suggest that the effective area of occupancy is substantially smaller than its extent of occurrence. In fact, our model did not detect an isolated effect of grass height, indicating that vegetation height *per se* is not a relevant attribute for the species. Consistent with this, we did not record the species in several patches of tall grassland or broad-leaved herbaceous vegetation that lacked seed heads or woody elements. Moreover, several areas predicted as suitable in eastern regions by Dias et al. (2023) currently correspond to intensive croplands or grazing systems dominated by short grass (Bueno et al. 2021). In this context, it is important to recognize that the species’ effective occupied area is likely much smaller than that reported as its extent of occurrence, with direct implications for conservation planning.

### Conservation recommendations

Conserving these road verges entails the management of approximately 6.7 km² of habitat. We consider this to be a relatively small area that, if properly managed, could sustain a reproductive group of the Marsh Seedeater, as well as other bird species of global conservation concern. This area is state-owned and lacks potential agronomic use, which facilitates its allocation for conservation purposes.

Active management of road verges is crucial to promote suitable habitat for the Marsh Seedeater. In this context, we recommend maintaining tall, uncut grass whenever possible. Current state management of road verges is largely based on mechanical mowing. When cutting is required for road safety or other reasons, it should be avoided during the austral spring–summer and not conducted across the entire width of the verge, prioritizing selective or delayed mowing schemes instead. As Marsh Seedeaters seem to locate the nest in tall grassland at 5 m off the road, and this part of the verge is typically cut for road safety, we strongly recommend doing this cut before birds arrive and nesting season starts (early October) or after it ends (mid to late February).

Promoting the habitat conditions required by the Marsh Seedeater requires coordination among the Ministerio de Transporte y Obras Públicas, the Ministerio de Ambiente, departmental governments, and local producers who occasionally use road verges for grazing. This management approach is particularly recommended in areas with higher probabilities of occupancy identified in this study, especially north of Route 15 near Cebollatí, and along sections of Route 14 in the vicinity of Bañados de India Muerta, close to Lascano town. However, it is important to consider that, apart from road verges, more areas within this landscape should be managed to Marsh Seedeater. Small light or non-grazed tall grass patches in-between crop fields such as rice and soybean could provide valuable habitat to the species.

The information generated in this study is also relevant for promoting suitable habitat conditions in other productive systems such as cattle grazed grasslands. The Marsh Seedeater has been recorded in livestock-grazed fields, apparently under low stocking rates (Vizentin-Bugoni et al. 2013). In this context, continuous grazing with stocking-rate adjustment may represent a management strategy compatible with both bird conservation and livestock production (Aldabe et al. 2023b). This grazing approach aims to maintain the low herbaceous stratum—generally of higher nutritional value and preferred by livestock—at an average height above 10 cm. This ensures adequate availability of high-quality forage for livestock while preventing grazing on tall grasses used by the Marsh Seedeater, which are less digestible for the cattle. This way, livestock meets their forage requirements mainly by consuming the low herbaceous layer, while the tall herbaceous stratum remains largely ungrazed and available for the Marsh Seedeater. When these tall grasses, such as species of *Paspalum* and *Andropogon*, are well conserved and not grazed, they can complete their reproductive cycle, and produce a good amount of seeds, providing the Marsh Seedeater with the food resources it requires. At the same time, the high availability of good-quality forage allows livestock systems to achieve satisfactory production levels (Claramunt et al. 2018; Do Carmo et al. 2018).

## Supplementary material

The supplementary material for this article can be found at [doi]

## Acknowledgements

This project benefited from field assistance from Diego Castelli, Diego Caballero, Sasha Hackembruck, and Luis Aldabe. Susana Moreno and Marc Kéry provided support with data modeling. Mikaela Cúparo created the drawing for the graphical abstract. Funding was provided by the Mohamed bin Zayed Species Conservation Fund, the Disney Conservation Fund, and internal funds from the Universidad de la República, Uruguay.

---

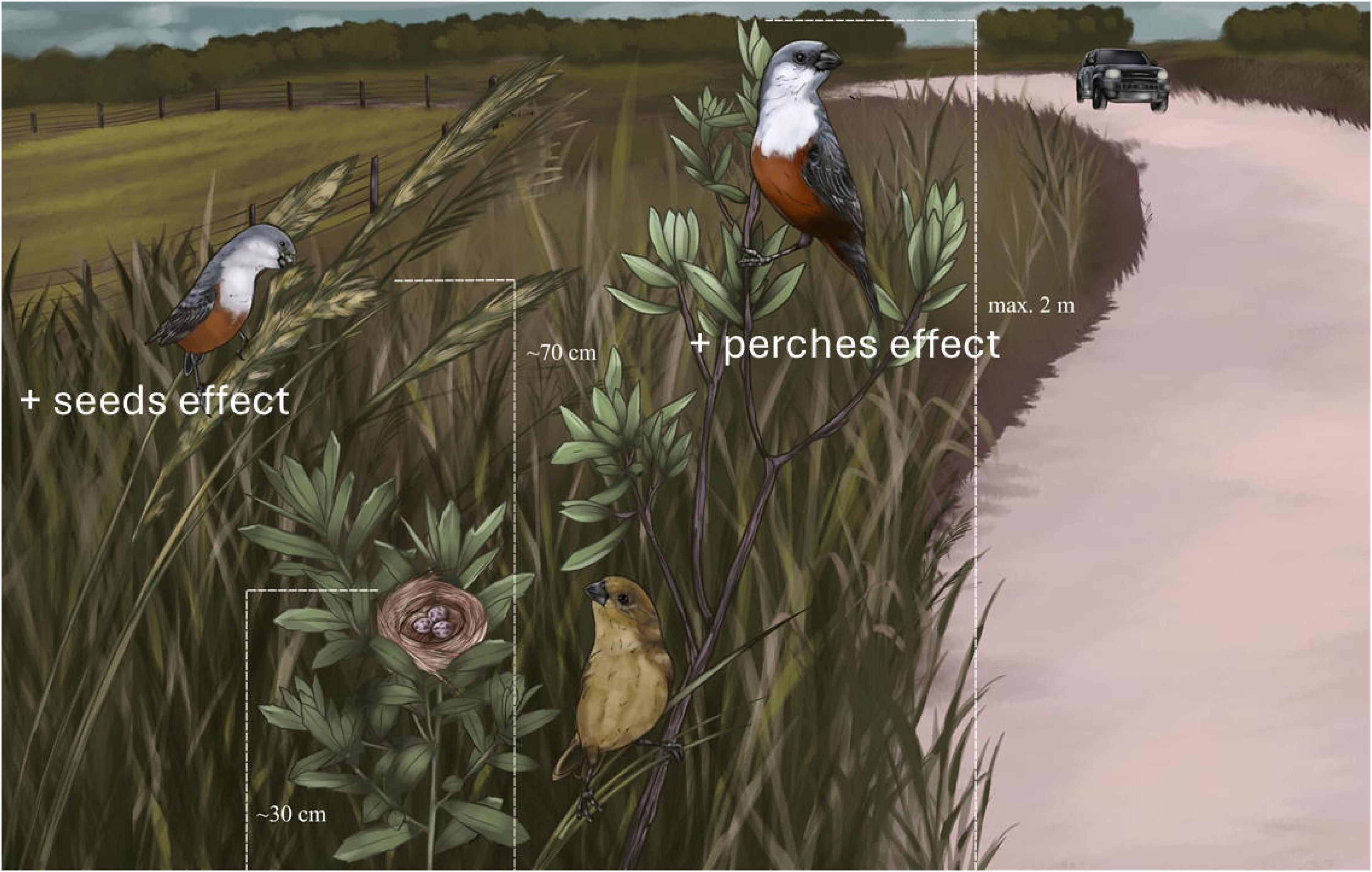

## References

Aldabe J., Morán-López T., Soca P., Blumetto O. and Morales J.M. (2023a). Bird species responses to rangeland management in relation to their traits: Rio de la Plata Grasslands as a case study. Ecological Applications 34, e2933. 10.1002/eap.2933

Aldabe J., Rocca P.I. and Claramunt S. (2009). Uruguay. In Devenish C., Diaz Fernández D.F., Clay R.P., Davidson I. and Yépez Zabala I. (eds.), Important Bird Areas Americas - Priority sites for biodiversity conservation, Quito: Birdlife International, pp. 383–392.

Aldabe J., Sánchez-Iriarte A.I., Rivas M. and Blumetto O. (2023b). Managing grass height for birds and livestock: insights from the Río de la Plata grasslands. Rangeland Ecology and Management 92, 113–121. 10.1016/j.rama.2023.10.004

Arenas J.M., Escudero A., Mola I. and Casado M.A. (2017). Roadsides: an opportunity for biodiversity conservation. Applied Vegetation Science 20, 527–537. 10.1111/avsc.12328

Azpiroz A.B., Isacch J.P., Dias R.A., Di Giacomo A.S., Fontana C.S. and Palarea C.M. (2012). Ecology and conservation of grassland birds in southeastern South America: A review. Journal of Field Ornithology 83, 217–246. 10.1111/j.1557-9263.2012.00372.x

BirdLife International. (2025). Species factsheet: Marsh Seedeater Sporophila palustris. Available at https://datazone.birdlife.org/species/factsheet/marsh-seedeater-sporophila-palustris (accessed 2 November 2026).

Browne M., Turbek S.P., Pasian C. and Di Giacomo A.S. (2021). Low reproductive success of the endangered Iberá Seedeater in its only known breeding site, the Iberá Wetlands, Argentina. Ornithological Applications 123, duab008. 10.1093/ornithapp/duab008

Bueno C., Alves F.L., Pinheiro L.M., Pérez L., Agostini V.O., Fernández E.H.L. et al. (2021). The effect of agricultural intensification and water-locking on the world’s largest coastal lagoonal system. Science of the Total Environment 801. 10.1016/j.scitotenv.2021.149664

Claramunt M., Fernández-Foren A. and Soca P. (2018). Effect of herbage allowance on productive and reproductive responses of primiparous beef cows grazing on Campos grassland. Animal Production Science 58, 1615–1624. 10.1071/AN16601

Cozzani N. and Zalba S. (2009). Estructura de la vegetación y selección de hábitats reproductivos en aves del pastizal pampeano. Ecologia Austral 19, 35–44.

Depalma D.M. and Mermoz M.E. (2019). Ground nesting birds in roadside borders of the argentine pampas: Habitat use and predation risk of artificial nests. Revista Brasileira de Ornitologia 27, 261–274. 10.1007/BF03546072

Dias R.A., Marcon A.P., Kappes B.B., Azpiroz A.B., Gonçalves Barbosa F., Bencke G.A. et al. (2023). A new analytical framework for Maxent species distribution models unveils complex spatiotemporal suitability patterns for two migratory seedeaters (Aves: Sporophila) of conservation concern. Ecological Informatics 77, 102189. 10.1016/j.ecoinf.2023.102189

Do Carmo M., Cardozo G., Jaurena M. and Soca P. (2018). Demonstrating control of forage allowance for beef cattle grazing Campos grassland in Uruguay to improve system productivity. Tropical Grasslands 7, 35–47. 10.17138/tgft(7)35-47

Doser J.W., Finley A.O., Kéry M. and Zipkin E.F. (2022). spOccupancy: An R package for single-species, multi-species, and integrated spatial occupancy models. Methods in Ecology and Evolution 13, 1670–1678. 10.1111/2041-210X.13897

Fisher R.J. and Davis S.K. (2010). From Wiens to Robel : A review of grassland-bird habitat selection. Journal of Wildlife Management 74, 265–273. 10.2193/2009-020

Fondell T.F. and Ball I.J. (2004). Density and success of bird nests relative to grazing on western Montana grasslands. Biological Conservation 117, 203–213. 10.1016/S0006-3207(03)00293-3

Franz I., Chiarani E., Bastazini V.A.G., Boldrini I.I. and Fontana C.S. (2025). Nest site selection by a grassland-dependent Neotropical passerine, the Tawny-bellied Seedeater *Sporophila hypoxantha*. Ornithology Research 33. 10.1007/s43388-024-00217-w

Franz I., Vizentin-Bugoni J., Repenning M., Rovedder C.E., Boldrini I.I. and Fontana C.S. (2024). Seeds consumed by three sympatric species of threatened Sporophila seedeaters: Lessons for conservation and grassland restoration. Bird Conservation International 34, e36. 10.1017/S0959270924000340

Garibaldi L.A., Zermoglio P.F., Jobbágy E.G., Andreoni L., Ortiz de Urbina A., Grass I. et al. (2023). How to design multifunctional landscapes? Journal of Applied Ecology 60, 2521–2527. 10.1111/1365-2664.14517

Luke S.G. (2017). Evaluating significance in linear mixed-effects models in R. Behavior Research Methods 49, 1494–1502. 10.3758/s13428-016-0809-y

Martin T.E. and Geupel G.R. (1993). Nest-monitoring plots: methods for locating nests and monitoring success. Journal of Field Ornithology 64, 507–519.

Robel R.J., Briggs J.N., Dayton A.D. and Hulbert L.C. (1970). Relationships between visual obstruction measurements and weight of grassland vegetation. Journal of Rangeland Management 23, 295–297. 10.2307/3896225

Shochat E., Wolfe D.H., Patten M.A., Reinking D.L. and Sherrod S.K. (2005). Tallgrass prairie management and bird nest success along roadsides. Biological Conservation 121, 399–407. 10.1016/j.biocon.2004.05.012

Silva J.M. (1999). Seasonal movements and conservation of Seedeaters of Genus Sporophila in South America. Studies in Avian Biology 19, 272–280.

Vizentin-Bugoni J., Areta J.I., Di Giacomo A.G., Di Giacomo A., Jacobs F. and Afonso Coimbra M.A. (2013). Breeding biology and conservation of the Marsh Seedeater *Sporophila palustris*. Bird Conservation International 23, 147–158. 10.1017/S0959270913000221

